# Induction of replicative stress by controlled DNA polymerase depletion elicits a remodeling of the lipid droplet landscape

**DOI:** 10.64898/2026.12.02.770813

**Authors:** Kseniya Samardak, Marie Dorme, Clément Benedetti, Volker Bäcker, María Moriel-Carretero

## Abstract

Crosstalk and coordination between different metabolic pathways are essential to warrant cell and organismal homeostasis. Two such important processes, namely maintenance of genome integrity and lipid storage, have yet remained without evidenced connection for a long time. We and others have, in the recent years, uncovered a bidirectional influence by which damages in the DNA trigger changes in lipid membrane composition and lipid storage equilibria and, reciprocally, membrane identity can feedback to impact the way DNA damage signalling and repair are executed. Among the most recurrent responses, we observed that different types of DNA damage elicit the formation of different populations of lipid droplets (LD), organelles specialized in lipid storage and release. In short, we found that breaks in the DNA, provoked by chemical or physical means, lead to the formation of cytoplasmic LD. In contrast, problems in DNA replication elicited by chemical genotoxins lead to an accumulation of LD in the nucleoplasmic space. It remained to be assessed, however, if the induction of replicative stress by purely genetic means has a similar outcome. Here we answer this question by engineering *Saccharomyces cerevisiae* strains in which core replisome components are targeted for degradation in a controlled manner. We find that these depletions are accompanied, in a specific, robust and reproducible fashion, by an increase in LD, reinforcing the notion that genotoxic stress elicits LD responses. However, none of these depletions was accompanied by a marked increase in the frequency of nuclear LD-positive cells. Thus, the genetic, sudden depletion of core DNA synthesis activities did not reproduce the effects observed upon pharmacological induction of replicative stress. By contextualizing all the data gathered in recent years, we propose a model in which DNA mobility may condition mechanical responses at the nuclear envelope capable of launching diverse lipid alterations.

## Introduction

Cellular homeostasis relies on the coordination between multiple pathways concerning the main biomolecules, a central one of them being DNA. DNA, the genetic material, can suffer from damages, and timely detection and repair of such problems ensure genome stability preservation. The same goes for the process of DNA duplication, termed DNA replication, which must be done timely and faithfully to warrant transmission of an accurate genetic material. Mechanistically, DNA replication is inherently asymmetrical[1]: because replicative DNA polymerases synthesize DNA exclusively in the 5’-3’ direction, the two antiparallel parental DNA strands cannot be copied by the same mechanism[1], [2], thus necessitating different enzymatic activities. Consequently, the leading DNA strand is synthesized continuously, following the direction of CMG helicase-imposed fork progression direction, in a process mainly accomplished by DNA polymerase ε; whereas the lagging DNA strand is synthesized discontinuously, as short DNA segments termed Okazaki fragments[1], [2], [3], primarily by DNA polymerase δ. On both nascent DNA strands, DNA replication begins, at each required site, with the synthesis of a short RNA-DNA primer by the DNA polymerase α–primase complex[1], [4]. Of note, because lagging strand synthesis continuously necessitates starting synthesis at multiple sites, DNA polymerase α is a major contributor to the duplication of this strand. Yet, because DNA polymerase α-primase has a limited processivity, and lacks 3’-5’ exonuclease proofreading activity[5], the remaining of the task, for both lagging and leading strands, is handled to the processive, proofreading-proficient replicative polymerases δ and ε[2], [4], [6], [7]. Together, replicative DNA polymerases (α, ε, and δ) constitute the core of DNA-synthesizing machinery at the replisome[2].

The fine coordination between these machineries, the availability of deoxyribonucleotides (dNTP, the building blocks of DNA), as well as the possibility of smoothly opening the DNA by the helicase, in the absence of roadblocks or damages to the backbone, ensure replication completion, fidelity and integrity. However, when any of these players is altered, the process of DNA duplication is put at risk, a phenomenon termed replicative stress. Cells immediately respond to this challenge by slowing down the speed of the concerned replication machinery (the replication forks) and also of forks progressing elsewhere[8]; by the prevention of new replication events (origin firing); the remodelling of DNA-protein interactions within the replisome to adopt a “resistance” conformation, and by the intervention of repair or catch-up strategies to restore a normal situation, among others. This orchestrated program, the DNA damage response (DDR), ensures this way the preservation, to the best of the possibilities, of genome integrity (reviewed in[9]).

Another type of biomolecules essential for cellular homeostasis are lipids, which act as building blocks of membranes, signalling molecules and energy stores. Central to this variety of functions are lipid droplets (LD), organelles in charge of the storage of lipid reservoirs for multiple purposes, including energy accumulation, lipid protection, detoxification of membranes from excess / toxic lipids, platforms titrating proteins, signalling hubs, and more (reviewed in[10]). They are composed of a neutral lipid core surrounded by a glycerophospholipid monolayer and an associated surface proteome[11]. The neutral lipid core consists, primarily, of triacylglycerols (TAG) and sterol esters (SE), both lacking a large polar head group and prone to form a hydrophobic, oil-like phase[12]. Since the interface between this phase and the surrounding aqueous environment would carry a high energetic cost, the surrounding glycerophospholipids act as surfactants: their polar head groups face the aqueous phase, while their acyl chains point inward to the neutral lipid core[12], [13]. This geometry also explains why LD are bounded by a monolayer rather than a bilayer, given that a single leaflet accommodates the aqueous-hydrophobic interface[12]. This monolayer emerges from the endoplasmic reticulum (ER) membrane lipids, with a blister of the core neutral lipids accumulating underneath. The budding LD emerges towards the cytoplasm, giving rise to a cytoplasmic LD (cLD). However, when the same phenomenon occurs within the leaflets of inner nuclear membrane (INM), a specialized subdomain of the ER, the LD become nuclear (nLD) (reviewed in[14]). It is worth mentioning that the functions of nLD, if any, are poorly explored (reviewed in[14]).

Despite having remained unexplored for a long time, the connection between the mechanisms ensuring genome integrity and lipid homeostasis is now an emerging topic (reviewed in[14], [15], [16]). For example, we recently reported that pharmacological or CRISPR-Cas9-mediated enzymatic induction of DNA double strand breaks (DSB) triggers the emergence of SE-enriched cLD[17]. This SE storage promotes a reduction of free sterols in the ER membranes, an immediate outcome of which is that the lipid exchange between the membranes of the ER and the Golgi is impaired. In turn, this leads to the accumulation of the phosphoinositide PI4P at the Golgi, and we discovered that this PI4P is bound by the DNA damage-signalling kinase Tel1^ATM^. Tel1^ATM^ being “trapped” this way at the Golgi, its nuclear pool is progressively titrated, thus serving to extinguish the alert to DNA damage. In sum, a feedback loop mediated by lipids warrants the timely extinction of the alert to DNA damage and ensures the resumption of normal cell activities[17]. Beyond the finding that DSB elicit the formation of cLD, and the discovery of a functional impact associated to this loop, we also uncovered in the past that difficulties during DNA replication provoked by genotoxins are accompanied by the formation of nLD[18]. Yet, the conclusion that replicative stress is accompanied by a gain in nLD was not confronted to a strategy in which replicative stress was induced in a genetic manner. This had to do with the fact that our initial motivation at the time was to evaluate if genotoxins, whose frequent use in the clinics have therapeutical potential, affected other biomolecules beyond DNA integrity.

To broaden our understanding of the crosstalk between DNA integrity and lipid metabolism, in this work we wanted to challenge the model that replicative stress is accompanied by nLD emergence using a genetic and inducible strategy. We have achieved this goal by depleting either Pol1 or Pol2, core and essential subunits of two replicative DNA polymerases, using an auxin-inducible degron (AID) strategy. Briefly, the DNA polymerase α-primase is a heterotetrametric complex encoded by four essential genes, organized in two functional modules: a polymerase module, including Pol1 and Pol12, and a primase module, comprising Pri1 and Pri2[19]. We have targeted Pol1, the largest subunit, which carries the polymerase active site and belongs to the B family of replicative DNA polymerases[5], [19]. Concerning DNA polymerase ε in *S. cerevisiae*, it is a heterotetramer composed of the catalytic subunit Pol2 and three accessory subunits Dpb2, Dpb3, and Dpb4[20], [21], [22]. The Pol2 subunit, which we have targeted, has an unusual duplicated architecture[23]: while its N-terminal region contains an active B family DNA polymerase domain and a 3’-5’ exonuclease domain, catalysing DNA synthesis and proofreading, respectively [6], [23], its C-terminal region contains an inactive polymerase-like module, specialized in protein-protein interactions, required for origin firing and association with replicative helicase[24], [25].

We find that both depletions are accompanied, in a specific, robust and reproducible fashion, by an increase in LD, further adding to the body of evidence that genotoxic challenge elicits LD responses. However, none of these depletions was accompanied by a marked, clear increase in the frequency of cells displaying nLD. In this sense, Pol1 depletion led to a reproducible, modest, yet not significant increase, while Pol2 depletion did not cause any change in this parameter. Thus, the genetic, sudden depletion of core DNA synthesis activities did not reproduce the effects observed upon induction of replicative stress pharmacologically. By putting in perspective all the data reported by us and others in the recent years, we suggest a model in which DNA mobility may condition mechanical responses at the nuclear envelope (NE) capable of launching diverse lipid alterations.

## Results

### Establishment of a genetic system to induce replicative stress through AID*-mediated depletion of replicative DNA polymerases

To impair replication fork progression while avoiding potential collateral effects as such caused by genotoxic treatments, we individually targeted essential subunits of two replicative DNA polymerases in *S. cerevisiae*, namely the catalytic subunits Pol1 and Pol2 of DNA polymerases α and ε, respectively (Fig. 1a, top). We used an AID system for their conditional depletion[26]. The strategy leverages the plant-specific response to the hormone auxin. Acting through the evolutionarily conserved SCF ubiquitin-proteasome machinery, it allows the targeted degradation of auxin-responsive proteins[27]. In plants, these proteins belong to the AUX/IAA family of transcriptional repressors and contain a conserved auxin-sensitive degron. In the presence of auxin, this degron is recognized by TIR1, an F-box-containing protein that acts as a substrate recognition component of the SCF E3 ubiquitin ligase complex[28]. Subsequently, the auxin-dependent interaction between TIR1 and degron-containing proteins mediates the recruitment of the latter to the SCF complex, resulting in their polyubiquitination by SCF-E2 ubiquitination machinery and degradation by the proteasome. We fused a shorter variant of the auxin-sensitive degron sequence, termed AID* [29], to the C-terminus of either Pol1 or Pol2 (Fig. 1a, middle). To this end, we generated two mutant strains, each carrying the *AID*-6×FLAG* cassette at the 3’ end of the endogenous coding sequence - *POL1 or POL2* - in a parental strain constitutively expressing *OsTIR1-9×myc* (Fig. 1a, bottom).

**Figure 1.**
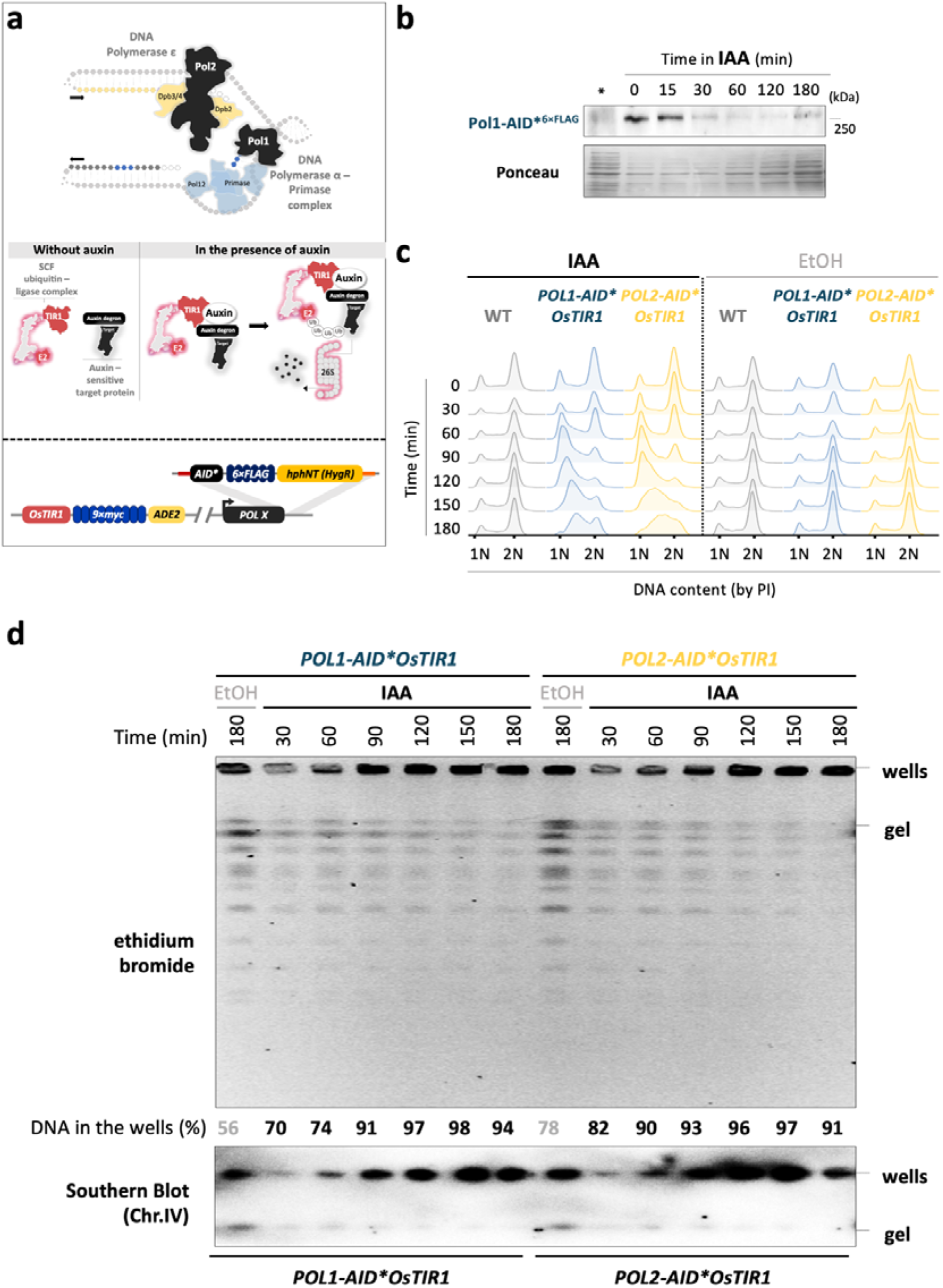
**Induced depletion of Pol1 or Pol2 generates replicative stress. a, top**: Scheme of the replicative DNA polymerases targeted in *S. cerevisiae* to provoke replicative stress (see main text for details). The Pol1 and Pol2 subunits, targeted for conditional depletion, are depicted in black. Non targeted subunits of DNA polymerase ε are shown in yellow (Dpb3/4, Dpb2), while non targeted subunits of DNA polymerase α-primase are depicted in blue (Primase, Pol12). The RNA-DNA primer synthesized by DNA polymerase α-primase is depicted as blue hexagons, while the DNA synthesized by DNA polymerase ε is shown as yellow hexagons. Black arrows indicate the direction of DNA synthesis on each DNA strands. **a, middle:** Auxin-dependent mechanism for conditional protein depletion. In the absence of auxin, the two essential components of this mechanism - TIR1 protein and the auxin degron-containing target protein – are constitutively expressed but do not form a stable complex. In the presence of auxin, TIR1 binds to the target protein in an auxin-dependent manner and recruits it to the SCF complex. The target protein is subsequently polyubiquitinated and degraded by the 26S proteasome. **a, bottom:** Genetic strategy used to generate *S. cerevisiae* strains for AID*-mediated depletion of Pol1 or Pol2. The *OsTIR1-9×myc* cassette is constitutively expressed in the parental strain, while the *AID*-6×FLAG* cassette was individually integrated at the 3’ end of the endogenous *POL X* coding sequence, *POL X* denoting each of the two targeted *loci: POL1* or *POL2*. Epitope tags are depicted in blue, and selectable markers are shown in yellow. Grey rectangles indicate homology regions between the 3’ end of *POL1* or *POL2 locus* and the *AID*-6×FLAG* cassette. **b.** Functional assessment of AID*-mediated Pol1 depletion. Exponentially growing asynchronous *POL1-AID*OsTIR1* cells were treated with 1mM IAA, and samples were collected for western blot analysis using an anti-FLAG antibody. Ponceau S staining is shown as total protein loading control. The band labelled “*” corresponds to a protein extract from a wild-type strain, used to identify potential non-specific immunoreactive bands. **c.** Flow cytometry profiles of the control and experimental strains exposed to the IAA or to the vehicle molecule ethanol (EtOH). Samples from asynchronous cultures subjected for the indicated times to the aforementioned treatments were labelled with propidium iodide (PI) and retrieved for cytometry analysis to assess the DNA content (x-axis) at each time. 1N refers to one DNA content, and corresponds to the G_1_ phase of the cell cycle, while 2N indicates a full genome duplication, corresponding to the G_2_/M phase of the cell cycle. **d.** Representative images of PFGE and Southern blot analyses in *POL1-AID*OsTIR1* and *POL2-AID*OsTIR1* cells (from left to right). Asynchronous cell cultures were treated with EtOH or 1 mM IAA. Samples were collected at the indicated time points, embedded into agarose plugs and analysed by PFGE followed by Southern blot. **Top panel**, ethidium bromide-strained agarose gel; **bottom panel**, Southern blot. Following electrophoresis, DNA was transferred to a Hybond-N^+^ membrane and hybridised with [^α-32^P] dCTP-labelled probes specific to chromosome IV. The percentage of DNA retained in the wells, quantified from the Southern blot signal, is indicated between two images.

We then assessed whether the resulting C-terminally AID*-tagged proteins could be expressed at detectable levels and whether their abundance decreases following treatment with indole-3-acetic acid (IAA, an auxin). For this purpose, we analysed by western blot the asynchronous *POL1-AID*OsTIR1* and *POL2-AID*OsTIR1* cell cultures treated with IAA for up to 180 min. Pol2-AID*^6×FLAG^ could not be detected under the tested conditions, thereby preventing us from assessing the functionality of the AID* system for Pol2 depletion. This likely reflects a weak basal expression of this protein, and is in agreement with the previously reported poor detection of a similarly tagged protein[29]. In contrast, Pol1-AID*^6×FLAG^ was efficiently detected at the expected size of approximately 250 kDa by anti-FLAG immunoblotting before IAA addition (t = 0 min), while the control, untagged strain yielded no signal (Fig. 1b, *, 0). Following IAA addition, Pol1-AID*^6×FLAG^ level remained relatively stable during the first 15 min of treatment, then drastically decreased from 30 min and on. This decrease was observed despite comparable or slightly higher total protein loading, as assessed by Ponceau S staining (Fig. 1b). This confirmed the efficiency and the inducibility of the AID* system for Pol1-AID* depletion.

We next asked if this IAA-induced manipulation had the predicted effect of hampering DNA replication. In that case, deficient progression and / or completion of the DNA synthesis (S) phase of the cell cycle would be expected. Despite our impossibility to detect IAA-induced depletion of Pol2, the Pol2-AID* strain was tested, as this does not rule out a potential effective depletion whose effect could still be seen by assessing cell cycle profiles. Exponentially growing, asynchronous cultures of the parental strain (Fig. 1c, “WT”, expresses the OsTIR1 protein), and of the Pol1-AID*^6×FLAG^ and Pol2-AID*^6×FLAG^ strains were monitored by flow cytometry every 30 min, up to 180 min, after the addition of IAA, or of the vehicle ethanol (EtOH) (Fig. 1c, from top to bottom). Before starting the experiment, all three strains displayed a profile typical of exponential growth, with a modest peak of cells bearing a haploid content of DNA (1N, G_1_ phase), and a main peak of cells with double DNA content (2N, G_2_/M phase), while a third population was found between both peaks, corresponding to cells undergoing DNA replication (S phase). This profile remained unchanged in time in the three strains when the vehicle molecule ethanol was added (Fig. 1c, right). Importantly, the profiles corresponding to the experimental strains, expressing Pol1-AID*^6×FLAG^ and Pol2-AID*^6×FLAG^, displayed a progressive and neat shift towards accumulation of most cells of the population in the S phase of the cell cycle. This was visible from 60 min since IAA addition and became very marked at the final timepoint. Beyond slight differences, targeting Pol1 or Pol2 appeared to provoke a very similar alteration in the cell cycle profiles, suggesting that their individual depletions indeed elicit difficulties during DNA replication, at least as seen at the cell population level.

To reinforce this notion, we last assessed DNA replication at the chromosomal level by performing pulsed field gel electrophoresis (PFGE). Unlike conventional gel electrophoresis, which effectively separates DNA fragments up to 20 kb, PFGE allows the resolution of intact *S. cerevisiae* chromosomes, ranging in size from approximately 230 kb to 3 Mb[30]. In addition, PFGE allows to evaluate the chromosomal replicative status, since fully replicated yeast chromosomes appear as linear DNA fragments that can enter the agarose gel, where they migrate according to their size; while chromosomes undergoing DNA replication contain replication intermediates that restrict chromosome migration and result in their accumulation in the wells[31]. The experimental design was identical to the one reported above for the cytometry. We migrated DNA prepared in agarose plugs corresponding to all the timepoints since IAA addition and the last timepoint (t = 180 min) of ethanol addition as a control, and visualized it using ethidium bromide staining. For ethanol-treated samples, the profile was consistent with the simultaneous presence of fully replicated linear chromosomes (gel signals) and replicating ones (gel signals, as expected from an asynchronously growing cell population). Following IAA treatment, all samples from AID*-tagged strains showed a progressive decrease in the intensity of fully replicated chromosomes that migrate into the gel and a parallel increase in signals retained in the wells, an effect more pronounced at the final time points of IAA treatment (t = 150 and t = 180 min). We confirmed this observation by transferring the DNA from the gel to a nitrocellulose membrane that was then subjected to Southern blot. We used a probe targeting three different *loci* in chromosome IV, which migrates relatively close to the wells due to its high molecular mass. Southern blot confirmed that, during the time course upon IAA treatment, chromosome IV signals progressively accumulated within the wells, reaching more than 94 % of the total signal per lane, and this for both AID*-tagged strains. Altogether, we conclude that IAA treatment of Pol1- and Pol2-AID*-tagged strains, which induces the accumulation of cells in S phase and of replicating DNA molecules, impairs the correct execution of DNA replication, thus represents a genetic strategy to induce replicative stress.

“Spots-in-yeasts” is a reliable plugin for LD identification, classification and quantification

Having established AID*-mediated Pol1 or Pol2 depletion as an experimental model to genetically induce replicative stress, our goal was to evaluate its potential impact on the genesis of LD. To enable reliable analysis of BODIPY-stained LD while minimizing experimenter-dependent bias, we aimed to implement an automated image-analysis workflow. To this end, we developed the “Spots-in-yeasts” plugin. This tool automatically segments individual yeast cells, their nuclei and BODIPY-stained LD, then counts the detected LD and assigns each of them to one of three categories according to their position relative to an mCherry-Pus1-defined nuclear region: nuclear (nLD), perinuclear (pLD) or cytoplasmic (cLD) (Fig. 2a).

**Figure 2.**
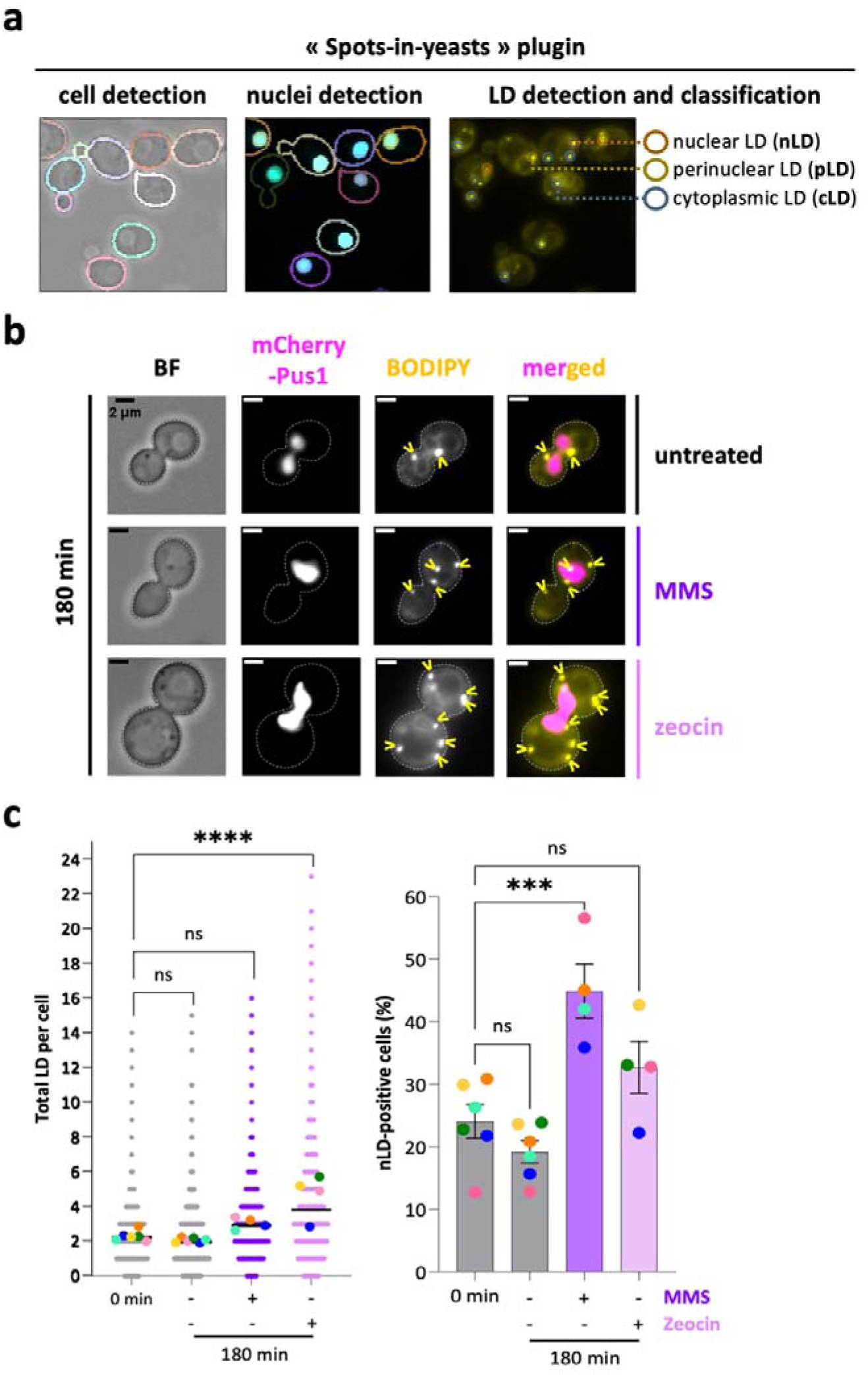
Validation of the “Spots-in-yeasts” plugin for the detection, quantification and classification of LD. **a.** The wild-type *S. cerevisiae* strain was modified to express mCherry-tagged Pus1 from its own promoter, and used as a fluorescent marker for nucleoplasm visualization. Exponentially growing cells were left untreated, or were treated with 100 µg/mL zeocin, or with 0.1 % MMS. Samples were collected at the indicated time points and stained with BODIPY 493/503 just prior to immediate imaging of living cells using epifluorescence microscopy. Acquired images were analysed using the “Spots-in-yeasts” plugin. The detection and assignment performed by the plugin on the brightfield (cell detection), mCherry-Pus1 (nuclei detection) and BODIPY 493/503 (LD detection) channels are shown. The coloured lines delineating the cells or nuclei were arbitrarily assigned by the plugin. LD classification is automatically established by the plugin, with cLD encircled in blue, nLD in red, and pLD in yellow. **b.** Representative images, acquired after 180 min of the indicated treatments, showing from left to right brightfield (BF), mCherry-Pus1, BODIPY 493/503 and merged mCherry-Pus1/BODIPY 493/503 signals. Cell boundaries are delineated by dashed lines. LD are annotated with yellow arrowheads. Scale bar is 2 µm. **c.** Graphs plotting the data provided by “Spots-in-yeasts”. Grey was attributed to control conditions, dark violet to MMS treatment and light pink to zeocin. **c, left:** the total number of LD counted per cell is indicated by dots. The bigger dots represent the mean value out of independent experiments. Dots in light blue, orange, yellow and dark green stem from old datasets, originally quantified by the experimenter[17], [18] , which were reassessed using “Spots-in-yeasts”; dots in dark blue and pink stem from new experiments performed in the context of this work. Horizontal bars indicate the mean of the means. One-way ANOVA analyses were run to assess potential significant differences between the means. Only statistically significant ones are indicated. **c, right:** The percentage of cells containing at least one nLD was plotted. Error bars correspond to the standard error of the mean (SEM). Colour code and statistical analyses as in **c, left**. ***; *p* < 0.001; ****; *p* < 0.0001; ns, non-significant.

Because the “Spots-in-yeasts” plugin’s ability to specifically detect, accurately count and classify LD needed to be validated, we assessed its performance by comparing plugin-generated measurements with pre-existing manual quantifications reported by us in the past. In *S. cerevisiae*, zeocin-induced DNA lesions, but not replicative stress triggered by the genotoxins hydroxyurea (HU) and methyl methanesulfonate (MMS), lead to an increase in the total LD number[17]. In contrast, these latter treatments provoke an increase in the proportion of cells in the population harbouring nLD without any apparent change in overall LD number per cell, while zeocin treatment does not significantly lead to more cells displaying nLD[18]. We therefore tested whether these complementary LD phenotypes could be reproducibly detected by automated image analysis. Furthermore, we repeated those experiments to further challenge the consistency of our data in time. To this end, mCherry-Pus1-expressing (otherwise control) cells were left untreated, or exposed to 100 µg/mL zeocin, or to 0.1 % MMS, and LD imaged using epifluorescence microscopy by addition of BODIPY immediately prior to imaging (Fig. 2b).

We plotted the total number of LD per cell counted by “Spots-in-yeasts” as clouds of points, and highlighted the mean value of each individual experiment by a coloured, bigger dot (Fig. 2c). In all cases, the colour code corresponds to two old datasets and two newly generated datasets per genotoxin. The reproducibility was excellent, for *1)* both old and new experiments yielded clustering results; *2)* the overall results that emerged from the new quantifications provided essentially the same message we had reported in the past: while the DSB-inducing agent zeocin leads to a neat increase in the overall LD number per cell (yet not in the nucleus), the replicative stress-provoking drug MMS triggers a marked increase in the number of cells displaying LD in their nuclei, the whole without a significant increase in the total number of LD per cell (Fig. 2c). After this exigent verification, we conclude that the plugin “Spots-in-yeasts” accurately detects, categorizes and quantifies LD in *S. cerevisiae* according to their subcellular location.

### Genetic and pharmacological induction of replicative stress remodel the LD landscape differently

We exploited the same experimental design as earlier to ask if the depletion of Pol1 or Pol2 elicits any alteration in the LD panorama. As a reminder, asynchronous cultures of the parental strain (“WT”, expresses the OsTIR1 protein), and of the Pol1-AID*^6×FLAG^ and Pol2-AID*^6×FLAG^, were subjected to IAA addition, or to the vehicle ethanol (“EtOH”), or nothing (“untreated”) for 180 min. We then imaged LD after dying them with BODIPY (Fig. 3a), and subjected images to systematic classification and quantification by “Spots-in-yeasts”, plotting data with the same logic as that used in Fig. 2 (Fig. 3b,c). Of note, the efficient depletion of the targeted proteins could already be deduced by the butterfly-like aspect of nuclei, which were half-way in the mother cell, and half-way segregated into the daughter cell, a feature of cells experiencing difficulties during replication[32].

**Figure 3.**
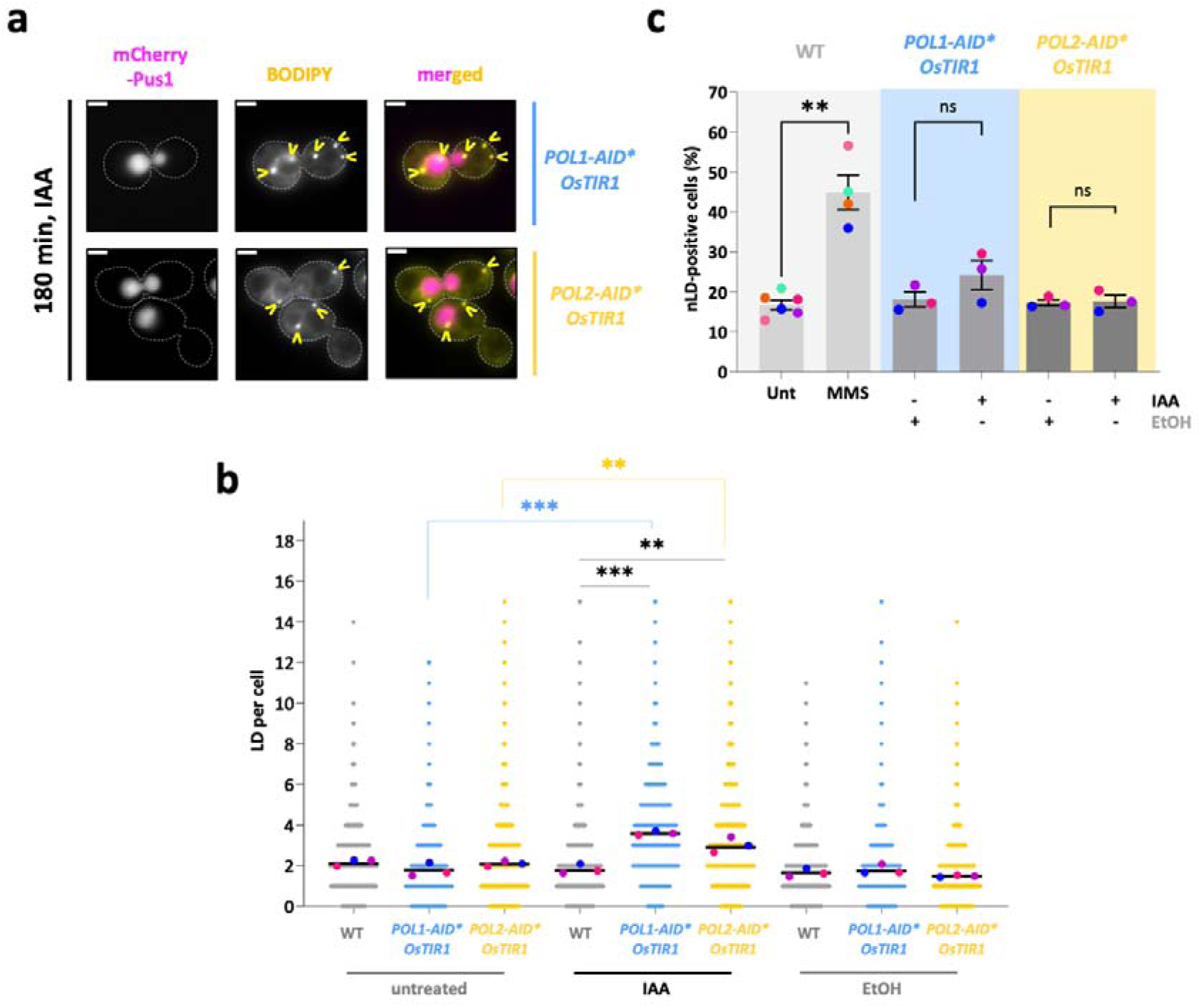
Study of LD dynamics in response to Pol1 or Pol2 depletion. **a**. Exponentially growing cells expressing Pol1-AID* (blue), Pol2-AID* (yellow) or no tag (WT, grey), treated either with 1 mM IAA or with the vehicle molecule ethanol were visualised by epifluorescence microscopy after 180 min of treatment by prior incubation with BODIPY 493/503, in order to label LD. Representative images, acquired after 180 min of the indicated treatments, showing from left to right mCherry-Pus1, BODIPY 493/503 and merged mCherry-Pus1/BODIPY 493/503 signals. Images were analysed using “Spots-in-yeasts”. Cell boundaries are delineated by dashed lines. Yellow arrowheads indicate individual LD. Scale bar is 2 µm. **b.** The total number of LD counted per cell is indicated by dots. The bigger dots represent the mean values out of three independent experiments. Horizontal bars indicate the mean of the means. One-way ANOVA analyses were run to assess potential significant differences between the means. Only significant ones are indicated. **c.** The percentage of cells, out of three independent experiments, containing at least one nLD was plotted. Error bars correspond to the SEM. A *t*-test analysis was run, within conditions, for each pair of data. ***; *p* < 0.001; **; *p* < 0.01; ns, non-significant. Data for the wild type (WT) comes from Fig. 2 and has been included here as a reference.

We did not find any change in the total number of LD per cell between the untagged and the AID*-bearing strains when left without treatment, or when treated with ethanol (Fig. 3b, untreated, EtOH). Also, ethanol treatment led to a general, very weak decrease in this value for all three strains when compared with its corresponding untreated condition, although this did not reach statistical significance (Fig. 3b, compare EtOH with untreated). Importantly, while treating the WT strain with IAA for 180 min led to strictly no change in the total number of LD per cell with respect to the lack of IAA addition, IAA supplementation in the AID*-tagged strains led to a flagrant increase in the number of LD per cell that was highly significant (Fig. 3b, IAA). The strong clustering of the means obtained from three independent experiments also allows to claim that the effect observed upon depletion of Pol1 has a more marked effect on LD induction than Pol2 depletion, although we cannot interpret whether this is due to an inherent stronger inhibition of replication, or to a technical difference when depleting the concerned proteins.

When we calculated the percentage of cells displaying at least one LD per nucleus, we observed that depleting Pol2 had strictly no effect, while depleting Pol1 systematically increased this percentage, although very modestly each time, thus not reaching statistical significance out of three independent experiments (Fig. 3c). Indeed, this slight increase contrasts with the effect seen for MMS on the WT strain, included in the graph for comparison, which markedly raises the percentage of cells bearing nLD.

Out of this assessment, we conclude *1)* that triggering replicative stress by genetic ablation of Pol1 or Pol2 elicits a robust remodelling of the LD landscape, mainly (for Pol1) or exclusively (for Pol2) consisting on an increase in cLD numbers; *2)* that the poor or even absent induction of cells bearing nLD upon Pol subunit depletion informs on genetic and pharmacological inductions of replicative stress not eliciting the same responses (see discussion).

## Discussion

In this work, we have created two *S. cerevisiae* strains thanks to which to induce replicative stress in a genetic manner, achieved by inducing (one at a time) the targeted and controlled depletion of two essential subunits of DNA polymerases, either Pol1, from polymerase α, or Pol2, from polymerase ε. Moreover, we have developed a proficient plugin to identify, classify and count the number of LD per cell in an unbiased, rapid and reproducible manner. Those two developments have allowed us to enquire if causing replicative stress *via* a genetic strategy, thus getting rid of the possible collateral effects of commonly used genotoxins, also provokes a LD emergence response.

In the past, we have reported that imposing different types of DNA damage onto cells is accompanied, systematically, by the detection of new LD. This means a net increase in total LD number per cell, and / or the appearance of LD in a subcellular compartment where they were not detected before. For example, in response to DSB imposed on the DNA using the radiomimetic agent zeocin, we detected a robust increase in the total number of LD per cell[17]. When assessing where these were, only a very modest, non-significant increase was detected inside the nucleus ([18], Fig. 2c). Thus, we concluded that DSB are accompanied by a net increase, thus formation, of cLD. In contrast, treating cells with agents recognized to pose challenges to the progression of replication forks (that is, to cause replicative stress), such as MMS or HU, was not accompanied by a major increase in total LD counts, yet more of these LD could be seen inside the nucleus, implying that the polarity of LD birth had been inversed ([18], Fig. 2c). Other tested drugs, such as 4-NQO or camptothecin (CPT), provoked a hybrid situation, with for example CPT triggering the strongest formation of cLD as well as a modest but significant raise in nLD[17], [18]. Given that CPT causes replicative stress but also induces the formation of DNA substrates that resemble a DSB[33], [34], we proposed a simple, somehow binary interpretation picturing that DSB elicit cLD while replicative stress elicits nLD formation.

A further supporting evidence in this sense was that DNA DSB induction by the specific targeting of the nuclease Cas9 to 59 genomic positions[35] also led to a raise in the counts of cLD[17]. This experiment dismissed the possibility that the cLD augmentation upon zeocin treatment was due to any collateral effect of this genotoxin. In contrast, the conclusion that replicative stress is accompanied by a gain in nLD had never been confronted to a strategy in which replicative stress was induced in a genetic manner. Indeed, we had observed that cells permanently deprived of the helicase Sgs1, a key enzyme handling problems during replication[36], presented with an elevated basal level of nLD[18]. But this experiment relying on a constitutive gene deletion, the effect could also be explained by some kind of adaptation. Moreover, despite the importance of Sgs1, this protein is not a core replication factor. Thus, challenging the model that replicative stress is accompanied by nLD emergence using a genetic and inducible strategy was pending.

In this work we have achieved this goal by depleting either Pol1 or Pol2, core and essential subunits of two replicative DNA polymerases, upon addition of auxin. The first major observation is that both depletions are accompanied, in a specific, robust and reproducible fashion, by an increase in total LD number. This further adds to the body of evidence indicating that genotoxic stress elicits LD responses. The second major observation is that none of these depletions was accompanied by a marked, clear increase in the frequency of cells displaying nLD. In this sense, Pol1 depletion led to a reproducible, modest, yet not significant increase, while Pol2 depletion did not cause any change in this parameter. Thus, the genetic, sudden depletion of DNA synthesis activities, which could be defined as pure replicative stress, did not reproduce the effects observed upon induction of such a stress pharmacologically. What is to be understood from this contradiction?

One possible interpretation is that the perturbation provoked in the core of these DNA polymerases is creating a problem that rapidly evolves into broken DNA, which is a systematic elicitor of cLD, and not of nLD. However, we do not favour this possibility because we did not observe any signs of broken chromosomes at the bottom of the gels in our PFGE experiments (Fig. 1d). Furthermore, a similar approach was used to inducibly degrade the essential subunit of DNA polymerase δ, Pol3, and the molecular characterization of the DNA intermediates generated this way could not be undoubtfully ascribed to DSB[37], [38]. An alternative interpretation for the discrepancy we report here is that our binary model purporting that DSB induce cLD while replicative stress elicits nLD is very simplistic. Lipid redistribution (specifically, sterols) away from the NE (and up to the plasma membrane) was recently reported in response to a loss of chromatin attachment to the NE[39], suggesting that unleashing DNA from the NE dispatches resident lipids towards other membranes of the cell, likely through a mechanical, built-in mechanism ([40], revisited in[41]). A DSB is a drastic manner of releasing chromatin from the periphery, and confers to this molecule a sudden mobility. On the contrary, replication forks undergoing difficulty can become blocked, and accumulate torsional stress, the whole entailing, in severe cases, the creation of a “frozen” DNA intermediate. Resolution of this situation necessitates active detachment of chromatin from the nuclear periphery[42]. Thus, it could be that, the more “plastic” the DNA molecule suffering from DNA damage is, the more likely this translates into lipid mobilization away from the NE. In line with this, we reported in the past that the LD forming in response to DSB contained sterols that had been removed from the ER[17]. Reciprocally, it could be that, the more static and difficult to process a DNA intermediate is, the more susceptible it is to exert tension on the NE, thus imparting an opposite polarity, with LD being formed towards the nucleoplasm. In this context, it is worth naming that the strongest nLD inducer we monitored was MMS at 0.1%[18], a concentration at which forks suffer from complete arrest[8]. Moreover, overexpressing the nuclease Exo1, which can process these blocked substrates[43], but not its nuclease-dead version, alleviated the birth of nLD in response to this MMS treatment[18]. In the current work, we envision that sudden lack of proper DNA synthesis, due to the absence of Pol1 or of Pol2, creates single-stranded DNA regions on the template that are immediately susceptible of processing, thus providing plasticity to the fork, which may be at the base of, mainly, cLD formation. Our revisited model is presented in Fig. 4. In the following, it will be pertinent to characterize in molecular detail the underlying DNA intermediates that emerge upon Pol1 and Pol2 depletion to further challenge this updated interpretation, and the subnuclear localization where such DNA molecules are processed.

**Fig. 4.**
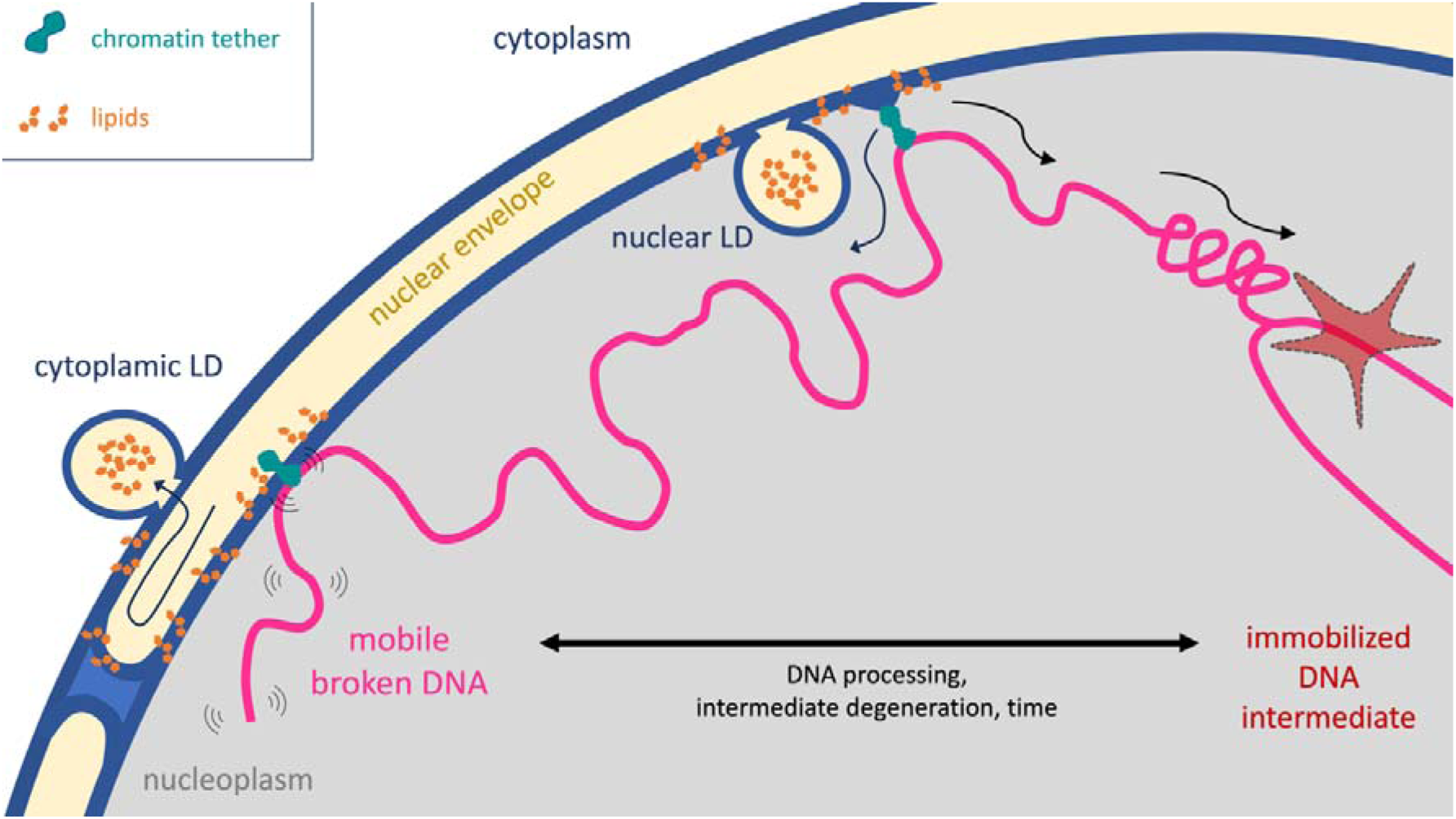
Revisited model. While we previously proposed a binary model by which DSB would elicit the formation of cLD while replicative stress would trigger nLD increase, we now refine this proposal in view of the data presented in this work. We propose that a gain in chromatin mobility, such as when the DNA is suddenly broken (pink DNA end, on the left), imparts changes at the NE, where the DNA is tethered by proteins, which in turn mobilises lipids composing the NE, mechanically launching their storage towards cLD (left). On the other extreme, DNA problems that immobilize DNA, such as severely damaged replication forks, and / or subjected to drastic torsional stress accumulating ahead, impose a tension on the NE that pushes towards the nucleoplasm (right). This may promote a concomitant propensity for LD to bud in this direction. In between these two scenarios, a myriad of DNA conformations may arise that possess different mobilities, for example if processed by fork reversal, or by resection. Each DNA conformation will display its own tendency to form cLD and nLD in different proportions, and these will evolve in time.

## Material and Methods

### Strain creation

Strains used in this study are defined in Table 1, and the plasmids and primers used to build them indicated in Table 2 and 3, respectively. AID* is a sequence containing aminoacids 71-114 from *Arabidopsis thaliana* IAA17 protein, corresponding to the minimal version of the original AID degron optimised for heterologous expression in *S. cerevisiae* [29]. For C-terminal AID* tagging of the targeted DNA polymerases’ subunits, the *AID*-6×FLAG-hphNT* cassette was amplified by PCR from the *pHyg-AID*-6×FLAG* plasmid using primers containing sequences homologous to the 3’ end of the *POL1* or *POL2 loci*. PCR reactions were performed using Platinum Taq Polymerase according to the manufacturer’s instructions. PCR product were then analysed by electrophoresis on a 0.8% agarose gels at 105 V for 30 min. Gels were stained with SYBR^TM^ Safe DNA gel stain and imaged under UV light. PCR products displaying the expected size were subsequently used for C-terminal AID* tagging of Pol1 or Pol2. The parental OsTIR1-expressing strain was transformed with the obtained PCR products, with the flanking homology regions directing their integration at the corresponding *loci* through homologous recombination using the standard lithium acetate / ssDNA carrier / PEG method. The resulting candidate strains were genotyped by PCR using a *locus*-specific forward primer, targeting the C-terminal region of the *POL1* or *POL2 locus*, and a common reverse primer, annealing to the N-terminus of AID* sequence. Verification PCR reactions were performed using TaqOzyme Polymerase or One Taq polymerase according to manufacturer’s instructions. PCR products were then analysed by electrophoresis on a 0.8% agarose gels at 105 V for 30 min. Gels were stained with SYBR^TM^ Safe DNA gel stain and imaged under UV light. The correct cassette insertion was validated by the presence of PCR products of expected size in Pol1-AID* and Pol2-AID*-tagged candidate strains, whereas no amplicons were detected in the corresponding untagged strains.

**Table 1.** ***S. cerevisiae* strains used in this study**

| **Strain** | **Genotype** | **Origin** |
|---|---|---|
| *MM-01* | *Mat a, trp1-1, can1-100, leu2-3,112, his3-11,15, ura3, GAL, psi+, RAD5* | *Philippe Pasero’s lab (PP-01)* |
| *MM-02* | *Mat α, trp1-1, can1-100, leu2-3,112, his3-11,15, ura3, GAL, psi+, RAD5* | *Philippe Pasero’s lab (PP-02)* |
| *MM-271* | *Mat a, trp1-1, can1-100, leu2-3,112, his3-11,15, ura3, GAL, psi+, RAD5, mCherry-PUS1::URA3* | *Moriel-Carretero’s Lab* |
| *MM-437* | *Mat a, trp1-1, can1-100, leu2-3,112, his3-11,15, ura3, GAL, psi+, RAD5, ade2-1::OsTIR1-9myc::ADE2* | *Philippe Pasero’s lab (PP-4092)* |
| *MM-525* | *Mat a, trp1-1, can1-100, leu2-3,112, his3-11,15, ura3, GAL, psi+, RAD5, mCherry-PUS1::URA3, ade2-1::OsTIR1-9myc::ADE2* | *This study* |
| *MM-551* | *Mat a, trp1-1, can1-100, leu2-3,112, his3-11,15, ura3, GAL, psi+, RAD5, ade2-1::OsTIR1-9myc::ADE2, mCherry-PUS1::URA3, POL1-AID\*(74-114)-6FLAG::HPH<sup>R</sup>* | *This study* |
| *MM-552, MM-553* | *Mat a, trp1-1, can1-100, leu2-3,112, his3-11,15, ura3, GAL, psi+, RAD5, ade2-1::OsTIR1-9myc::ADE2 , mCherry-PUS1::URA3, POL2-AID\*(74-114)-6FLAG::HPH<sup>R</sup>* | *This study* |

**Table 2.** Plasmid used in this study.

| **Plasmid** | **Origin** |
|---|---|
| *pHyg-AID\*(74-114)-6FLAG C-ter selection hphNT* | *Helle Ulrich’s lab (pSM409)* |

**Table 3.**
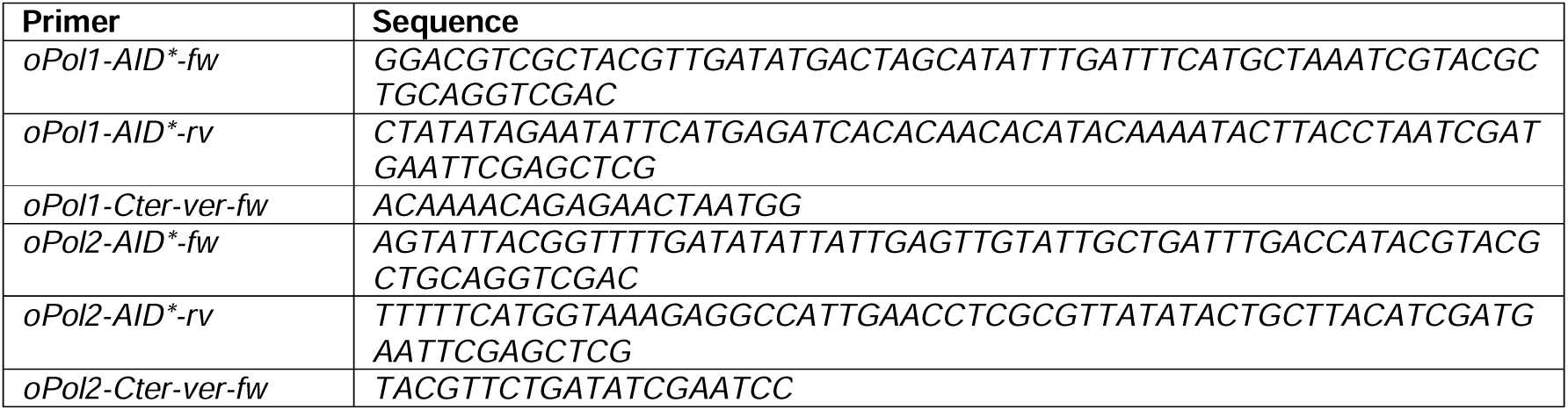
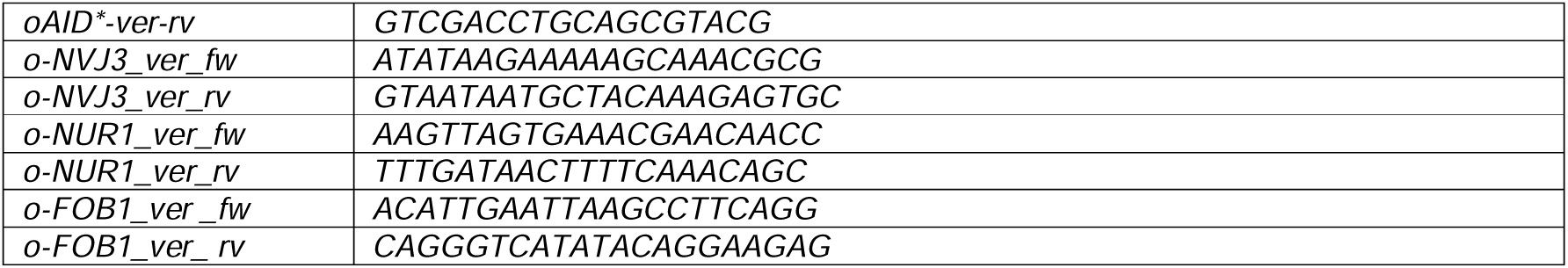
Primers used in this study.

### Growth in liquid medium and treatments

***Asynchronous cell culture***

Yeast cells from individual colonies were pre-inoculated in YPD medium and incubated for 7-8 h under agitation at 28°C or 30°C. The OD_600nm_ was measured, and cultures were diluted. Cells were subsequently incubated overnight under the same conditions to reach exponential growth phase. At the beginning of each experiment, growth was assessed by measuring OD_600nm_, and only cultures displaying OD_600nm_ = 0.4-0.6 were used. During the time course of each experiment, cultures were incubated under agitation at 28°C.

***IAA-mediated Pol1-AID* or Pol2-AID* depletion in liquid medium***

Exponentially growing cells were treated with IAA freshly prepared in ethanol to a final 1 mM concentration. Control samples were either left untreated or treated with ethanol and processed simultaneously with IAA-treated samples for further analyses. The efficiency of Pol1 or Pol2 depletion was systematically assessed by flow cytometry analysis using the delay in S-phase progression as a functional readout.

***Genotoxin treatment***

Exponentially growing cells were treated with the following genotoxic agents: 0.1% methyl metanesulfonate prepared in ethanol (MMS, 129925, Sigma-Aldrich, Saint-Quintin-Fallavier, France) or 100 µg/mL zeocin (R25001, Thermo Fisher Scientific, Illkirch-Graffenstanden, France).

### Flow cytometry

For each time point, 420 µL of exponentially growing cells were fixed with 1 mL of 100 % ethanol and stored at −20°C for further analysis. Pellets were incubated for 2 h at 50°C with 500 µL of 1X Na-citrate buffer (5 mM Na-citrate (Merck, 71497) with 0.5 mg/mL RNase A (Life Technologies SAS,12091039). 6 µL of 20 mg/mL of Proteinase K (Merck, P6556) was added, and samples were then incubated for an additional 1 h at 50°C. Cell aggregates were disrupted by sonication using a Vibracell 72405 Sonicator (one 3 s-pulse at 50% potency). 20 µL of this sonicated cell suspension was transferred to 96-well plates and treated over night at 4°C with propidium iodide solution (PI, (Life Technologies SAS, P3566)) (4 µg/mL PI prepared in 5 mM Na-citrate buffer for a final volume of 200 µL). Cell cycle analysis was performed using an ACEA Novocyte flow cytometer. Data were acquired, analysed and plotted with NovoExpress software. For data acquisition, slow flow rate (14 µL/min) was used. Cell events were detected based on Forward Scatter (FSC) and Side Scatter (SSC) optical parameters. DNA content was determined by PI fluorescence using a 488 nm excitation laser and a 615/620 nm detection filter. A total of 10000 cell events were acquired for each sample. For data analysis, cell populations were manually gated in two steps. First, a total cell population was selected based on the SSC/FSC plot. The selected gate was subsequently analysed by PI intensity. DNA content histograms were generated by plotting PI signals as a function of the number of cell events and processed using “Smooth” filter. Final graphs were obtained by overlaying individual histograms originating from the same technical replicate.

### Western blot

10 mL of exponentially growing cells were harvested at the indicated time points by centrifugation at 2.000 *g* for 5 min at 4°C. Cell pellets were immediately washed with 800 μL of ice-cold 20% trichloroacetic acid (TCA) (T9159, Merck) and stored at −20°C until protein extraction. Thawed samples were resuspended in 200 μL of ice-cold 20% TCA and disrupted by agitation at maximal speed with an equal volume of 0.5 mm glass beads (11079105, BioSpec Products, INC.) for 10 min at RT. Protein pellets were recovered by centrifugation at 1.000 *g* for 10 min at RT. Subsequently, proteins were extracted by pellet resuspension in 200 μL of home-made 2X Laemmli Buffer (62.5mM Tris-HCL pH 6.8 (T1503, Sigma-Alrich), 25% Glycerol (EU3555, EUROMEDEX), 5% 2-Mercaptoethanol (M3148, Sigma-Aldrich), bromophenol blue (B0126, Sigma-Aldrich)), and 100 μL of non-pH-adjusted 1M Tris. Protein extracts were heated at 96°C for 10 min, centrifuged at 1,000 *g* for 3 min at RT, and either loaded onto SDS-PAGE gels or stored at −20°C until further analysis. For detection of Pol1-AID*^6×FLAG^, Pol2-AID*^6×FLAG^ and OsTIR-c-Myc, protein samples were size-separated by electrophoresis at 150 V for 1h on home-made 8% SDS-PAGE gels (Resolving gel : 8% Acrylamide/Bis-acrylamide solution 37.5:1 (A3699, Sigma-Aldrich), 375 mM Tris-HCL pH 8.8, 0.1% SDS (3617760, EUROMEDEX), 0.05% Ammonium persulfate (APS) (A3678, Sigma-Aldrich), 0.05% TEMED (T9281, Sigma-Aldrich); Stacking gel : 6% Acrylamide/Bis-acrylamide solution 37.5:1, 65 mM Tris-HCL pH 6.8, 0.1% SDS, 0.05% APS, 0.05% TEMED). Proteins were transferred to 0.2 µm nitrocellulose membranes (1620112, Bio-Rad) using Trans-Blot Turbo Transfer System (Bio-Rad) (16V, 7min). For immunoblotting, membranes were stained with Ponceau S solution for 10 min and washed three times with 1X TBS-T (1X TBS containing 0.1% Tween-20). Membranes were then blocked for 45 min with 1X TBS-T supplemented with 5% dry milk, and washed once with 1X TBS-T. Blocked membranes were incubated overnight at 4°C with anti-FLAG M2 mAb Mouse (F3165, Sigma-Aldrich) antibody prepared at dilution 1:3000 in cold 1X TBS-T supplemented with 1% bovin serum (BSA) (04-100-812-D, EUROMEDEX) and 0.01% NaN_3_ (71289, Sigma-Alrich). Following primary antibody incubation, membranes were washed five times (3 min each) with 1X TBS-T. The primary antibodies (anti-FLAG, anti-c-Myc) was detected by chemiluminescence using HRP-conjugated anti-Mouse IgG Whole Molecule secondary Ab (A9044, Merck) diluted 1:5000 in 1X TBS-T containing 5% BSA for 1h at RT and washed five times (3 min each) with 1X TBS-T. Membranes were then developed with HRP substrate solution 1:1 (SuperSignal^TM^ Chemiluminescence Kit, 34580, Thermo Scientific) and imaged using an ImagerP2 system with automatic exposure settings.

### Live-cell epifluorescence microscopy

at each indicated time point, 1 mL of culture was harvested by centrifugation at 4.700 *g* for 3 min at RT. The excess supernatant was discarded and the cell pellet was resuspended in the remaining volume (≈ 50 μL). 3 µL of cell suspension was either directly mounted onto a glass coverslip (BPB018, RS France) or pre-incubated with BODIPY (by adding 1 µL of 100 µg/mL BODIPY (790389, Merck) in ≈ 50µL of cell suspension) just prior immediate imaging of living cells. Analysis was performed by epifluorescence upright widefield microscopy using a Zeiss Axioimager Z2 microscope controlled by ZEN Blue software. Images were acquired using a 63X Plan Apochromat oil-immersion objective (1.4 NA), an sCMOS Zyla 4.2 MP camera and X-Cite 120LED Boost illumination source with appropriate filter cubes. Acquisition settings were kept constant for each experimental condition. Brightfield (BF) images were acquired at 2.5 V illumination intensity. GFP fluorescence was acquired with exposure times of 30–150 ms for BODIPY, Texas Red fluorescence was acquired with exposure times ranging from 500 to 1500 ms for mCherry-Pus1. Each image was acquired at a single z-plane. For Texas Red–GFP visualization experiments, Texas Red channel was systematically illuminated first.

### Data analysis and graphical representation

images were analysed using appropriate plugins and functions in FIJI/ImageJ software. For the analysis of LD emergence and their subcellular localization, BODIPY-stained LD were automatically segmented, counted and classified using the “Spots-in-yeasts” package of Napari plugin developed by the Center for Image Analysis (CIA) at the Montpellier Resources Imagery (MRI) platform (MRI-CIA). The “Spots-in-yeasts” tool was designed using the experimental data presented in this work and is publicly available for download at https://github.com/MontpellierRessourcesImagerie/spots-in-yeasts [44]. Briefly, analysis was performed on a channel-wise Maximum Intensity Projection (MIP). Yeast nuclei (defined by mCherry-Pus1 signal) were segmented using a threshold. LD segmentation was then performed using the Laplacian of Gaussian (LoG) filter followed by the identification of extended local minima with a user-provided prominence. Yeast cells were segmented using a pre-trained Cellpose model (“cyto3”). For each cell, a mother and daughter assignment was performed using the Hopcroft-Karp algorithm, based on the creation of a bipartite graph, finding the maximum-cardinality matching. The two input partitions were determined according to the presence or not of a nucleus in each cell. The only existing edges at this point are for dividing nuclei, allowing explicit binding between a mother and its daughter. After LD segmentation and identification of individual cells, LD were classified into three groups depending on their position relative to the mCherry-Pus1-defined nuclear region: nLD (whose pixels were entirely segmented within the nucleus), pLD (whose pixels colocalized with nuclear periphery with at least one pixel located outside of nuclear region), and cLD (whose pixels were entirely segmented outside of the nucleus). Prior to analysis by “Spots-in-yeasts” tool, raw three-channel CZI images (BF, TexasRed for mCherry-Pus1, and GFP for BODIPY) were converted to the TIFF format using the “siy-convert-format.py” script (relying on Bio-formats) provided by MRI-CIA and publicly available through the tool repository. The converted images were then opened in the Napari interface using the “Spots-in-yeasts” package. Automatic analysis was performed with the following settings, determined by the experimenter and kept constant for all experimental conditions: Nucleus-to-Cell (N/C) threshold, 30%; LoG radius, 1; death threshold, 65535; minimal spot distance, 4; minimal spot area, 1; maximal spot area, 150; extent threshold and solidity threshold, 0.1; intensity threshold, 10%. Using a function available in napari, channels were split, and cells, nuclei and LD were segmented sequentially using the procedures described above. Images were processed in “one shot” mode (image per image) or in batch mode. For “one shot” mode, cells that were out of focus or displaying abnormal BODIPY staining were manually discarded from analysis by the experimenter, and exclusion criteria were uniformly applied across conditions. The calculated metrics corresponding to the number of each LD type were exported in “format_1845” (corresponding to custom CSV architecture) and plotted using GraphPad Prism 10. Given the focus of this study, only metrics corresponding to cLD, nLD and total LD number (comprising three LD types) were included in the final graphs. For all graphical representations, the mean value of analysed metrics was calculated for each independent experiment. For the graphical representation of the percentage of nLD-positive cells, the SEM were used to estimate how far the calculated mean is from the real mean of the sample population.

### Statistical analyses

GraphPad Prism (version 10) was used to statistically analyze the data. Two-sided *t*-*tests* or one-way ANOVA tests were applied, depending on the nature of the comparison, as specified in the corresponding figure legends.

### Pulse Field Gel Electrophoresis

10 mL of exponentially growing cell culture (OD_600nm_ = 0.8-1.1) were poisoned with ice-cold 0.1% NaN_3_ (Merck, 71289) to arrest cellular metabolism and harvested by centrifugation at 2.000 *g* for 3 min at 4°C. Cell pellets were washed with 1 mL of Tris-EDTA pH 8.0 (10 mM Tris-HCl, 50 mM EDTA), and directly processed for embedding in agarose plugs. Cell pellets were resuspended in 200 µL of freshly prepared Sec mix buffer, composed of 0.4 mg/mL Zymolyase 20T (MP Biomedicals, 8320921), 10 mM DTT (Merck, D9779), 0.33 X Sec buffer, and adjusted to a final volume with Tris-EDTA pH 8.0 (10 mM Tris-HCl, 50 mM EDTA). Sec buffer was prepared from 1X stock solution, containing 50 mM KH_2_PO_4_ pH 7.0, 100 mM EDTA pH 8.0, 1 M Sorbitol (Merck, S6021), and was equilibrated at 42°C before use. Cell suspensions were then mixed with 250 µL of 1.5% low melting point (LMP) agarose (Sigma, A9414), corresponding to a 1:1 ratio of cell suspension to LMP agarose. LMP agarose was prepared in H_2_0, melted for 1 h at 68°C and equilibrated at 42°C before use. Cell suspension-agarose mixtures were poured into molds, generating five 100 µL - agarose plugs per condition. Plugs were incubated for 20 min at RT followed by 20 min at 4°C to allow complete agarose polymerization. Five plugs from each time point were subsequently incubated on a rotating wheel at 37°C for 24 h with 5 mL of TE buffer. Then plugs were treated for two rounds (24 h per round) with 2 mL of Proteinase K solution (2 mg/mL PK, 2% Sarkosyl (Merck, L5777) prepared in TE buffer. Finally, plugs were washed three times (20 min each) with 5 mL of Tris-EDTA pH 8.0 (10 mM Tris-HCl, 50 mM EDTA). Plugs were then stored at 4°C in a fresh Tris-EDTA pH 8.0 solution until further analysis. Plugs were loaded onto a 1% agarose gel prepared in 0.5X Tris-Borate-EDTA (TBE) buffer and DNA was separated by pulsed field gel electrophoresis (PFGE) performed using a CHEF-Mapper XA system (Bio-Rad) for 24 h at 14°C with the following settings: 6V/cm, re-orientation angle = 120°, swich time 10-90 sec, linear ramp (a = 0). Following electrophoresis, gels were stained overnight under gentle agitation with 0.2 µg/mL ethidium bromide, and imaged under UV light.

### Southern blot

DNA in agarose gels was first depurinated by gel incubation in 500 mL of 0.25 M HCl for 30 min at room temperature under gentle agitation, followed by washing in distilled H_2_O for 10 min under the same conditions. Gels were subsequently incubated for 1 h in 500 mL of denaturation buffer (0.5 M NaOH, 1.5 M NaCl), washed again in water as described above, and incubated in neutralization buffer (0.5 M Tris-HCl pH 7.5, 1.5 M NaCl) for one additional hour. DNA was equilibrated in SSC 20X pH 7.0 (3 M NaCl, 0.3 M sodium citrate dehydrate (Merck, W302600) for at least 20 min. DNA was transferred onto a Hybond-N^+^ membrane (Dominique Dutscher, RPN203B) using a home-made capillary transfer system. The transfer assembly was performed by placing the components in the following order, from bottom to top: 3 Whatman papers soaked in 20X SSC solution, the agarose gel, the Hybond-N^+^ membrane, additional Whatman paper, filter paper and a weight for at least 24 h. Subsequently, DNA was immobilized on the membrane by UV crosslinking at 254 nm by exposing to 700m J/cm^2^ each side. Hybridization was performed using the mixture of three [^α-32P^] dCTP-labelled probes, individually targeting *FOB1, NUR1,* and *NVJ3 loci*, all in chromosome IV. Primers used for Southern Blot are indicated in 3. Images were visualised using Fiji / ImageJ software and the percentage of DNA retained in the wells was quantified using the Gel Analyzed plugin in the same software.

## Author Contributions

Conceptualization: K.S., M.D., C.B., V.B., M.M.-C.; Data curation: K.S., M.D., C.B., M.M.-C.; Formal Analysis: K.S., M.D., C.B., M.M.-C.; Funding acquisition: M.M.-C.; Investigation: K.S., M.D., C.B.; Methodology: K.S., M.D., C.B., V.B., M.M.-C.; Project administration: M.M.-C.; Supervision: V. B., M.M.-C.; Visualization: K.S., M.D. M.M.-C.; Writing – original draft: K.S., M.M.-C.; Writing – review & editing: K.S., M.D., C.B., V.B., M.M.-C.

## Data availability

all the data supporting this work is presented in it.

## Acknowledgments

We are thankful to the joint IGMM-CRBM ‘yeast media and technologies service’ for providing us with ready-to-use media. We thank Benjamin Pardo for having performed Southern blot. We acknowledge the imaging facility MRI, member of the national infrastructure France-BioImaging, supported by the French National Research Agency (ANR-24-INBS-0005 FBI BIOGEN). We thank the French National Research Agency (ANR) for supporting this work *via* the grants “PATHaFIX” (ANR-25-CE15-5302) and “SELDOM” (ANR-24-CE11-3401-02).

## Abbreviations

AID: auxin-inducible degron
c/nLD: cytoplasmic / nuclear lipid droplets
CPT: camptothecin
DDR: DNA damage response
DSB: DNA double strand break
ER: endoplasmic reticulum
EtOH: ethanol
GFP: green fluorescent protein
HU: hydroxyurea
IAA: indole-3-acetic acid
INM: inner nuclear membrane
MMS: methyl methanesulfonate
NE: nuclear envelope
PFGE: pulsed field gel electrophoresis
PI: propidium iodide
PI4P: phosphatidylinositol-4-phosphate
SEM: standard error of the mean
WCE: whole cell extract
WT: wild type
SE: sterol esters
TAG: triacylglycerols

## References

[1] R. E. Georgescu et al., ‘Reconstitution of a eukaryotic replisome reveals suppression mechanisms that define leading/lagging strand operation’, eLife, vol. 4, p. e04988, Apr. 2015, doi: 10.7554/eLife.04988.

[2] J. T. P. Yeeles, A. Janska, A. Early, and J. F. X. Diffley, ‘How the Eukaryotic Replisome Achieves Rapid and Efficient DNA Replication’, Mol. Cell, vol. 65, no. 1, pp. 105–116, Jan. 2017, doi: 10.1016/j.molcel.2016.11.017.

[3] R. Okazaki, T. Okazaki, K. Sakabe, K. Sugimoto, and A. Sugino, ‘Mechanism of DNA chain growth. I. Possible discontinuity and unusual secondary structure of newly synthesized chains.’, Proc. Natl. Acad. Sci., vol. 59, no. 2, pp. 598–605, Feb. 1968, doi: 10.1073/pnas.59.2.598.

[4] V. Aria and J. T. P. Yeeles, ‘Mechanism of Bidirectional Leading-Strand Synthesis Establishment at Eukaryotic DNA Replication Origins’, Mol. Cell, vol. 73, no. 2, pp. 199–211.e10, Nov. 2018, doi: 10.1016/j.molcel.2018.10.019.

[5] R. L. Perera, R. Torella, S. Klinge, M. L. Kilkenny, J. D. Maman, and L. Pellegrini, ‘Mechanism for priming DNA synthesis by yeast DNA Polymerase α’, eLife, vol. 2, p. e00482, Apr. 2013, doi: 10.7554/eLife.00482.

[6] T. Kesti, K. Flick, S. Keränen, J. E. Syväoja, and C. Wittenberg, ‘DNA polymerase epsilon catalytic domains are dispensable for DNA replication, DNA repair, and cell viability’, Mol. Cell, vol. 3, no. 5, pp. 679–685, May 1999, doi: 10.1016/s1097-2765(00)80361-5.

[7] M. Simon, L. Giot, and G. Faye, ‘The 3’ to 5’ exonuclease activity located in the DNA polymerase delta subunit of Saccharomyces cerevisiae is required for accurate replication’, EMBO J., vol. 10, no. 8, pp. 2165–2170, Aug. 1991, doi: 10.1002/j.1460-2075.1991.tb07751.x.

[8] J. Bacal et al., ‘Mrc1 and Rad9 cooperate to regulate initiation and elongation of DNA replication in response to DNA damage’, EMBO J., vol. 37, no. 21, p. e99319, Nov. 2018, doi: 10.15252/embj.201899319.

[9] B. Pardo, L. Crabbé, and P. Pasero, ‘Signaling pathways of replication stress in yeast’, FEMS Yeast Res., vol. 17, no. 2, Mar. 2017, doi: 10.1093/femsyr/fow101.

[10] R. V. Farese and T. C. Walther, ‘Essential Biology of Lipid Droplets’, Annu. Rev. Bio-chem., vol. 94, no. 1, pp. 447–477, Jun. 2025, doi: 10.1146/annurev-biochem-091724-013733.

[11] R. Leber, E. Zinser, G. Zellnig, F. Paltauf, and G. Daum, ‘Characterization of lipid particles of the yeast, Saccharomyces cerevisiae’, Yeast, vol. 10, no. 11, pp. 1421–1428, Nov. 1994, doi: 10.1002/yea.320101105.

[12] A. R. Thiam, R. V. Farese, and T. C. Walther, ‘The biophysics and cell biology of lipid droplets’, Nat. Rev. Mol. Cell Biol., vol. 14, no. 12, pp. 775–786, Dec. 2013, doi: 10.1038/nrm3699.

[13] K. Ben M’barek, D. Ajjaji, A. Chorlay, S. Vanni, L. Forêt, and A. R. Thiam, ‘ER Membrane Phospholipids and Surface Tension Control Cellular Lipid Droplet Formation’, Dev. Cell, vol. 41, no. 6, pp. 591–604.e7, Jun. 2017, doi: 10.1016/j.devcel.2017.05.012.

[14] K. Samardak, J. Bâcle, and M. Moriel-Carretero, ‘Behind the stoNE wall: A fervent activity for nuclear lipids’, Biochimie, vol. 227, no. Pt B, pp. 53–84, Dec. 2024, doi: 10.1016/j.biochi.2024.08.002.

[15] M. Moriel-Carretero, ‘Lipid–Nucleic Acid Interactions: Shaping Genetic Information’, Biol. Cell, vol. 117, no. 11, p. e70039, 2025, doi: 10.1111/boc.70039.

[16] M. M. Nava-García, S. Gehlot, W.-Y. S. Siu, and M. A. Baird, ‘Emerging roles of lipids in nuclear function and homeostasis’, J. Cell Sci., vol. 139, no. 12, p. jcs264599, Apr. 2026, doi: 10.1242/jcs.264599.

[17] S. Ovejero et al., ‘A sterol-PI(4)P exchanger modulates the Tel1/ATM axis of the DNA damage response’, EMBO J., vol. 42, no. 15, p. e112684, Jun. 2023, doi: 10.15252/embj.2022112684.

[18] S. Kumanski, R. Forey, C. Cazevieille, and M. Moriel-Carretero, ‘Nuclear Lipid Droplet Birth during Replicative Stress’, Cells, vol. 11, no. 9, p. 1390, Apr. 2022, doi: 10.3390/cells11091390.

[19] Z. Yuan, R. Georgescu, H. Li, and M. E. O’Donnell, ‘Molecular choreography of primer synthesis by the eukaryotic Pol α-primase’, Nat. Commun., vol. 14, no. 1, p. 3697, Jun. 2023, doi: 10.1038/s41467-023-39441-1.

[20] R. K. Hamatake, H. Hasegawa, A. B. Clark, K. Bebenek, T. A. Kunkel, and A. Sugino, ‘Purification and characterization of DNA polymerase II from the yeast Saccharomyces cerevisiae. Identification of the catalytic core and a possible holoenzyme form of the enzyme’, J. Biol. Chem., vol. 265, no. 7, pp. 4072–4083, Mar. 1990.

[21] M. E. Budd, K. C. Sitney, and J. L. Campbell, ‘Purification of DNA Polymerase II, a Distinct DNA Polymerase, from *Saccharomyces cerevisiae*’, J. Biol. Chem., vol. 264, no. 11, pp. 6557–6565, Apr. 1989, doi: 10.1016/S0021-9258(18)83384-1.

[22] T. Ohya, S. Maki, Y. Kawasaki, and A. Sugino, ‘Structure and function of the fourth subunit (Dpb4p) of DNA polymerase ε in Saccharomyces cerevisiae’, Nucleic Acids Res., vol. 28, no. 20, pp. 3846–3852, Oct. 2000, doi: 10.1093/nar/28.20.3846.

[23] Z. Yuan, R. Georgescu, G. D. Schauer, M. E. O’Donnell, and H. Li, ‘Structure of the polymerase ε holoenzyme and atomic model of the leading strand replisome’, Nat. Commun., vol. 11, no. 1, p. 3156, Jun. 2020, doi: 10.1038/s41467-020-16910-5.

[24] R. Dua, D. L. Levy, and J. L. Campbell, ‘Analysis of the essential functions of the C-terminal protein/protein interaction domain of Saccharomyces cerevisiae pol epsilon and its unexpected ability to support growth in the absence of the DNA polymerase domain’, J. Biol. Chem., vol. 274, no. 32, pp. 22283–22288, Aug. 1999, doi: 10.1074/jbc.274.32.22283.

[25] P. Goswami et al., ‘Structure of DNA-CMG-Pol epsilon elucidates the roles of the non-catalytic polymerase modules in the eukaryotic replisome’, Nat. Commun., vol. 9, no. 1, p. 5061, Nov. 2018, doi: 10.1038/s41467-018-07417-1.

[26] G. I. Mendoza-Ochoa et al., ‘A fast and tuneable auxin-inducible degron for depletion of target proteins in budding yeast’, Yeast, vol. 36, no. 1, pp. 75–81, Jan. 2019, doi: 10.1002/yea.3362.

[27] A. Shetty, N. I. Reim, and F. Winston, ‘Auxin-Inducible Degron System for Depletion of Proteins in Saccharomyces cerevisiae’, Curr. Protoc. Mol. Biol., vol. 128, no. 1, p. e104, Sep. 2019, doi: 10.1002/cpmb.104.

[28] N. Dharmasiri, S. Dharmasiri, and M. Estelle, ‘The F-box protein TIR1 is an auxin receptor’, Nature, vol. 435, no. 7041, pp. 441–445, May 2005, doi: 10.1038/nature03543.

[29] M. Morawska and H. D. Ulrich, ‘An expanded tool kit for the auxin-inducible degron system in budding yeast’, Yeast, vol. 30, no. 9, pp. 341–351, 2013, doi: 10.1002/yea.2967.

[30] D. C. Schwartz and C. R. Cantor, ‘Separation of yeast chromosome-sized DNAs by pulsed field gradient gel electrophoresis’, Cell, vol. 37, no. 1, pp. 67–75, May 1984, doi: 10.1016/0092-8674(84)90301-5.

[31] M. Moriel-Carretero and A. Aguilera, ‘Replication fork breakage and re-start: New in-sights into Rad3/XPD-associated deficiencies’, Cell Cycle, vol. 9, no. 15, pp. 3030–3034, Aug. 2010, doi: 10.4161/cc.9.15.12408.

[32] M. Garcia, S. Kumanski, A. Elías-Villalobos, C. Cazevieille, C. Soulet, and M. Moriel-Carretero, ‘Nuclear ingression of cytoplasmic bodies accompanies a boost in autophagy’, Life Sci. Alliance, vol. 5, no. 9, Sep. 2022, doi: 10.26508/lsa.202101160.

[33] B. Pardo, M. Moriel-Carretero, T. Vicat, A. Aguilera, and P. Pasero, ‘Homologous re-combination and Mus81 promote replication completion in response to replication fork blockage’, EMBO Rep., vol. 21, no. 7, p. e49367, Jul. 2020, doi: 10.15252/embr.201949367.

[34] L. Menin et al., ‘Tel1/ATM prevents degradation of replication forks that reverse after topoisomerase poisoning’, EMBO Rep., vol. 19, no. 7, p. e45535, Jul. 2018, doi: 10.15252/embr.201745535.

[35] M. Auboiron, J. Coiffard, S. Kumanski, O. Santt, B. Pardo, and M. Moriel-Carretero, ‘A CRISPR-Cas9-based system for the dose-dependent study of DNA double-strand break sensing and repair’, FEBS J., vol. 292, no. 21, pp. 5629–5658, 2025, doi: 10.1111/febs.70143.

[36] J. A. Cobb, L. Bjergbaek, K. Shimada, C. Frei, and S. M. Gasser, ‘DNA polymerase stabilization at stalled replication forks requires Mec1 and the RecQ helicase Sgs1’, EMBO J., vol. 22, no. 16, pp. 4325–4336, Aug. 2003, doi: 10.1093/emboj/cdg391.

[37] N. C. Koussa and D. J. Smith, ‘Limiting DNA polymerase delta alters replication dynamics and leads to a dependence on checkpoint activation and recombination-mediated DNA repair’, PLOS Genet., vol. 17, no. 1, p. e1009322, 2021, doi: 10.1371/journal.pgen.1009322.

[38] N. Saini et al., ‘Fragile DNA Motifs Trigger Mutagenesis at Distant Chromosomal Loci in Saccharomyces cerevisiae’, PLOS Genet., vol. 9, no. 6, p. e1003551, 2013, doi: 10.1371/journal.pgen.1003551.

[39] M. L. Sosa Ponce et al., ‘The Nuclear Envelope Proteins Esc1 and Mps3 Differentially Impact Sterol Gradients in Budding Yeast’, Biol. Cell, vol. 117, no. 7, p. e70024, 2025, doi: 10.1111/boc.70024.

[40] N. Kleckner et al., ‘A mechanical basis for chromosome function’, Proc. Natl. Acad. Sci. U. S. A., vol. 101, no. 34, pp. 12592–12597, Aug. 2004, doi: 10.1073/pnas.0402724101.

[41] M. Moriel-Carretero, ‘A case for DNA-membrane interactions in the responses to DNA damage’, J. Biol. Chem., vol. 302, no. 12, p. 113708, Dec. 2026, doi: 10.1016/j.jbc.2026.113708.

[42] R. Bermejo et al., ‘The replication checkpoint protects fork stability by releasing transcribed genes from nuclear pores’, Cell, vol. 146, no. 2, pp. 233–246, Jul. 2011, doi: 10.1016/j.cell.2011.06.033.

[43] C. Cotta-Ramusino et al., ‘Exo1 processes stalled replication forks and counteracts fork reversal in checkpoint-defective cells’, Mol. Cell, vol. 17, no. 1, pp. 153–159, Jan. 2005, doi: 10.1016/j.molcel.2004.11.032.

[44] doi : 10.5281/zenodo.24716449

